# DNA binding protein from starved cells (Dps) forms phase separated condensates with lipopolysaccharide: Implications for biofilms

**DOI:** 10.64898/2026.12.08.772310

**Authors:** Archit Gupta, Soumyajit Kar, Purnananda Guptasarma

## Abstract

DNA-binding protein from starved cells (Dps) is an abundant nucleoid-associated protein (NAP) present in bacterial cells that are in the stationary-phase. It replaces the growth-phase NAPs, HU-A, and HU-B, which have recently been shown to bind to both free lipopolysaccharide (f-LPS) and bacterial cell-surface lipopolysaccharide (c-LPS), and to function as glues that join bacteria to extracellular DNA (eDNA) in simulacrums of biofilms shown to exist in liquid-liquid phase separated (LLPS) states. Here, we report that Dps also binds to both f-LPS and c-LPS (like HU-A and HU-B) to form liquid-liquid phase separated (LLPS) ‘protein-LPS’ condensates. Our results indicate that eDNA, LPS, HU-A, HU-B and Dps can co-exist in the extracellular matrix of a bacterial biofilm in variegated LLPS states.

## Introduction

This research communication is part of a developing story that integrates intracellular and extracellular phenomena in bacteria relating to the liquid-liquid phase separation (LLPS) of mixtures of nucleic acids, proteins, and sometimes, charged membrane lipids. We showed some years ago that the binding of non-sequence-specific nucleoid-associated proteins (NAPs) to DNA leads to mutual macromolecular crowding, as well as mutual charge neutralization, of DNA and the NAPs, with this leading to the co-acervation of the two molecular species into condensates, through LLPS (Gupta et al., 2023). Our findings caused us to propose that LLPS is the generic mechanism of compaction that is responsible for the over ∼2000-fold compaction of genomic DNA within each bacterium; with LLPS serving to maintain each bacterial genome in a compacted state through successive rounds of replication and transcription, and with small sections of each genome packed into sub-micron-sized protein-DNA droplets that separate and/or coalesce (in concert with DNA transactional processes such as replication, or transcription, and the attendant changes in supercoiled status) while, however, remaining threaded-together covalently by the double-stranded genomic DNA circle.

Binding of the very same NAPs is also seen with any DNA that happens to get expelled into the extracellular environment, through cell lysis (Turnbull et al., 2016; Devaraj et al., 2019; Mandal et al., 2021; Buzzo et al., 2021; Baeza et al., 2021), with the difference that there is the further binding of such DNA-bound NAPs to lipopolysachharide (LPS), a charged lipid present on the outer membranes of bacteria such as Escherichia coli (Thakur et al., 2021). We showed some years ago that LPS is a proxy for DNA, due to the presence of sugar and phosphate moieties on the head group of LPS. These sugar-phosphate moieties allow LPS to mimic the backbone of DNA, and this causes NAPs such as HU-A, or HU-B, to bind to LPS through DNA-binding sites (Thakur et al., 2021). Such binding allows bacteria to undergo clumping, through binding of cell membrane-borne LPS to multimers of NAPs that are, in turn, bound to cell membrane-borne LPS on other cells, allowing bacteria to embed themselves within matrices of extracellular DNA (generally the main constituent of a bacterial biofilm) bound to NAPs. Recently, we showed that the very same LLPS that characterizes the genomic nucleoid within a bacterium, also stabilizes the extracellular environments of bacteria, in simulacrums of biofilms (Gupta et al., 2024). We showed that the constituents of the extracellular matrix of a biofilm also exist in a state of LLPS, and that this LLPS is supported by interactions amongst (i) NAPs such as HU-A, or HU-B, and (ii) DNA, or cell-surface LPS (c-LPS), or free LPS (f-LPS). Each such interaction independently gives rise to LLPS, with LLPS involving LPS-HU interactions always characterized by lower levels of liquidity than LLPS involving DNA-HU interactions (Gupta et al., 2024). We demonstrated that when multiple constituents are present together, heterotypic coacervates form (Gupta et al., 2023; Gupta et al., 2024), with E. coli cells displaying a clear tendency to associate with (and enter into) such coacervates (Gupta et al., 2024). Such observations indicate that free bacteria probably preferentially associate with biofilms that are already in existence, and also that the LPS upon the bacterial cell surface probably undergoes condensation into two-dimensional LLPS-states with HU.

HU is a growth phase NAP. Bacteria enter into stationary phase when nutritional conditions become limiting. At such time, HU-A and HU-B become replaced upon the genome by a different NAP, the DNA-binding protein from starved cells (Dps). The binding of Dps to DNA is less well understood than that of HU-A and/or HU-B. It is surmised that an intrinsically disordered region (IDR) possessing multiple lysine/arginine residues, and located at the N-terminus of the Dps chain, binds to DNA (Ceci et al., 2004). The Dps monomer assembles into a dodecameric three-dimensional structure containing an internal cavity, with the N- and C-termini of each monomer lying on the dodecamer’s outer surface (Grant et al., 1998). Consequently, Dps dodecamers are thought to bind to DNA through their outer surfaces, with DNA somehow ‘threading’ through some sort of a regular arrangement of Dps dodecamers which is almost crystalline, at the extremely high Dps concentrations that exist inside late-stage stationary phase cells (Chesnokov et al., 2023). This suggests that a stationary phase cell could very well disgorge Dps, through explosive lysis, to levels comparable to, or higher than, those of HU-A or HU-B. Such Dps could also encounter free LPS in a biofilm (shed by bacteria) as well as cell surface LPS. Notably, evidence exists for the presence of Dps in biofilms of E. coli (Eboigbodin et al., 2008), and H. influenzae (Pang et al., 2012), suggesting that the protein is indeed expelled through the lysis of stationary phase cells into the extracellular matrices of biofilms.

Since we had already demonstrated that Dps and DNA undergo LLPS, just as HU and DNA undergo LLPS (Gupta et al., 2023), and that HU and LPS undergo LLPS (Gupta et al., 2024), we became interested in examining whether Dps and LPS also interact, to undergo LLPS. Below, we demonstrate that Dps does indeed bind to LPS, like HU does, and that it also undergoes LLPS upon such binding with assistance from macromolecular crowding agents such as polyethylene glycol (PEG). While HU-A and HU-B are capable of autonomously undergoing phase separation with DNA, through mutual macromolecular crowding occuring in the absence of any macromolecular crowding agents such as PEG, the LLPS shown by HU with LPS, as well as by Dps with both DNA and LPS, requires the presence of PEG. Our findings suggest that when all four molecular species are present in free form, or as a part of fragmented genomes, both HU and Dps can act as molecular glues tethering bacteria to extracellular DNA maintaining biofilms in an LLPS state.

## Results

### Dps interacts with LPS

Figure 1A shows a sensorgram obtained using biolayer interferometry (BLI) in which purified 6xHis-tagged Dps (DNA-binding protein from starved cells) was first immobilized upon a Ni-NTA coated tip, with this leading to a sensing of mass loading upon the tip through the binding of Dps to the tip. This was followed by the addition of purified LPS (lipopolysachharide), with this leading to a further sensing of mass loading. Further, immersion of the tip in LPS-lacking buffer could be seen to lead to dissociation of LPS from the immobilized Dps, establishing that Dps is capable of binding to LPS. This binding was also confirmed using DLS (dynamic light scattering) experiments shown in Figure 1B, where LPS in micellar form with an average diameter of ∼55 nm, and Dps in native dodecameric form with an average diameter of ∼8nm, can be seen to turn into a species with an average diameter of ∼9-10 nm upon co-incubation. This suggests that the binding of Dps to LPS leads to the disappearance of LPS micelles, and to the formation of Dps dodecamers with a slightly-increased diameter, signifying the presence of LPS monomers around the Dps dodecamer. While, of course, the results relate to the use of specific concentrations of Dps and LPS, they do indicate that the binding of Dps to LPS is capable of ‘bleeding’ micelles of Dps away into bound LPS monomers. Supplementary Figure S1 (supported by the Supplementary Materials and Methods) presents data demonstrating that the recombinant Dps used was folded into native dodecamers.

**Figure 1.**
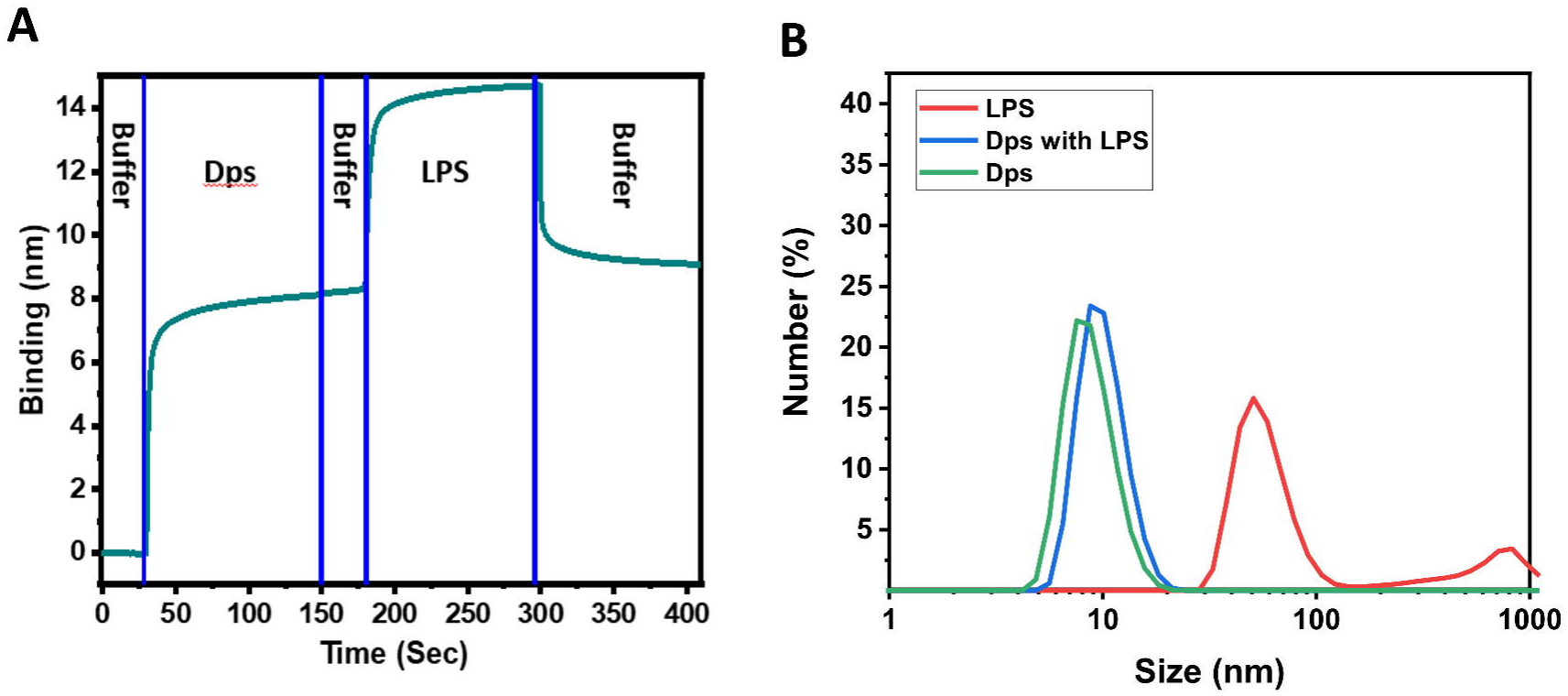
Dps binds to free LPS (f-LPS) *in vitro*. **A.** Biolayer Interferometry (BLI) sensorgram showing the sequential binding of Dps (12 μM dodecamer) to the 6xHis-derivatized tip’s surface; binding of LPS (0.2 mg/ml) to the tip-bound Dps; and dissociation of LPS from the tip-bound Dps. ***B.*** Dynamic Light Scattering (DLS) based assessment of conversion of Dps (10 μM) dodecamers (7-8 nm diameter; green curve) into LPS-coated Dps dodecamers (9-10 nm diameter; blue curve) through destruction of LPS micelles (1 mg/ml; 55 nm diameter; red curve).

### Dps-LPS interactions lead to bacterial cell clumping

Fluorescence microscopy was used to examine the binding of Dps to bacterial cell surface-borne LPS. For this, E. coli cells expressing green fluorescent protein (eGFP) were incubated with AlexaFluor 594 dye-conjugated Dps. The resultant images, shown in Figure 2A, indicate that Dps (emitting red light) is colocalized with E. coli cells (emitting green light). The fact that Dps is a dodecamer, with a central cavity and a roughly spheroidal shape formed by the assembly of four Dps trimers, suggests that Dps could bind to multiple E. coli cells and cause their clumping. This possibility was examined using fluorescence-activated flow cytometry through the sorting of cells. Figure 2B shows the forward scatter (FSC) plotted against the side scatter (SSC) for comparable populations of E. coli cells in the absence, and presence, of Dps. It is evident from these plots that Dps clumps E. coli cells, with a significant fraction of the E. coli cellular population displaying increased simultaneous FSC and SSC values, indicative of cellular clumping. We have already previously shown that a different nucleoid-associated protein (NAP) from E. coli, known as HU, binds to bacterial cell surface LPS and causes cellular clumping (Thakur et al., 2021). Thus, we further examined the combined effects of the presence of HU-B and Dps. Very interestingly, a synergistic effect is observed when both HU-B and Dps are present, with the appearance of a distinctly-different population of cells that are obviously clumped, showing increased FSC as well as SSC values. Figure 2C presents cell counts plotted as a function of FSC values, and shows how FSC values increase upon the addition of HU and/or Dps, but not upon the addition of a non-NAP control in the form of bovine serum albumin (BSA), with the inset showing histograms representing data for triplicates of experiments. Statistical analysis (one-way ANOVA) was performed by way of comparison of the control with HU, Dps, HU+Dps, and BSA, counts, for examination of statistical significance. The results of the analyses are shown using standard (asterisk) notations in Figures 2B and 2C, and also presented as Supplementary Table ST1.

**Figure 2.**
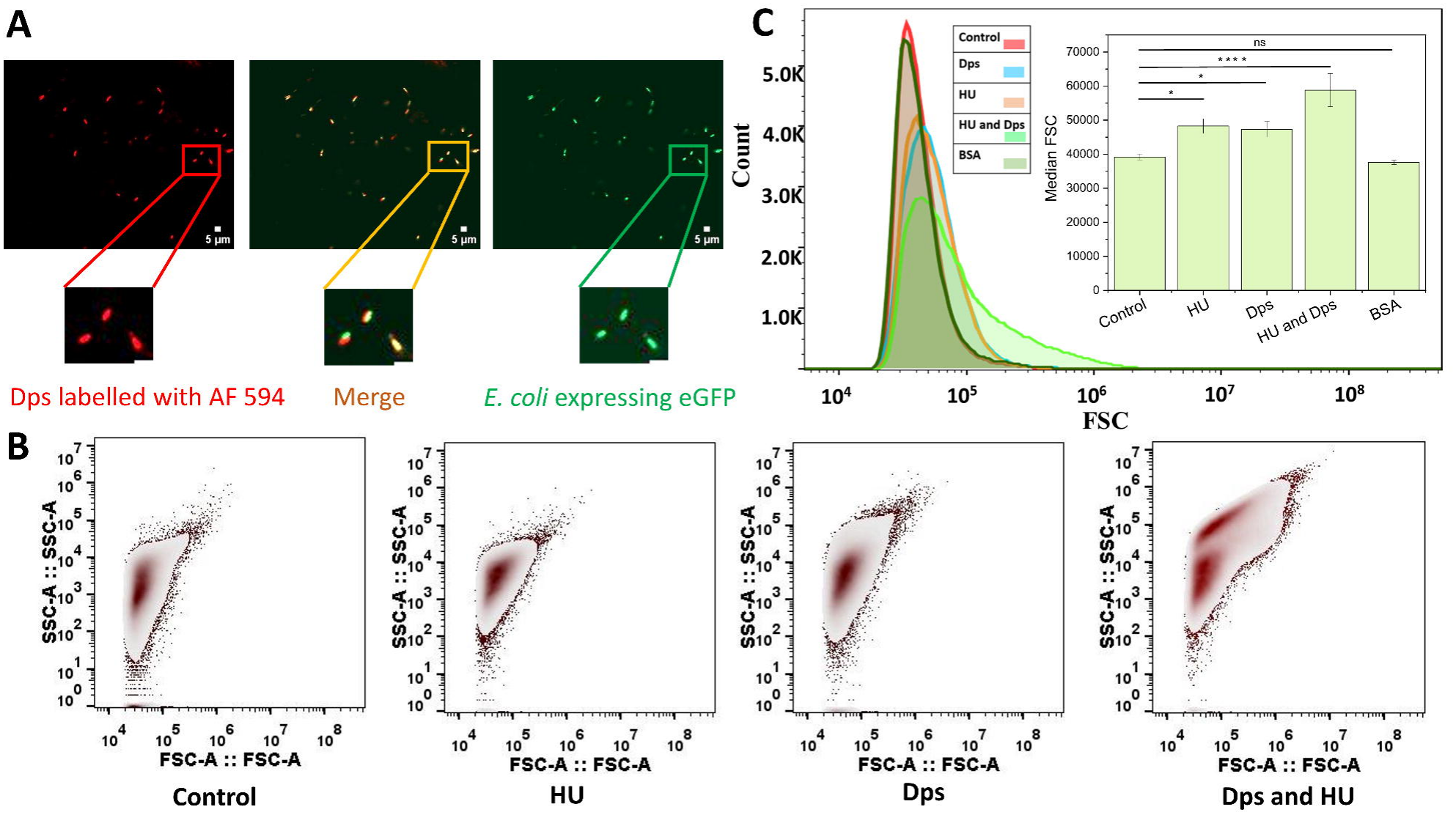
Dps binds to cell-bound LPS (c-LPS). ***A.*** Confocal fluorescence images demonstrating the localization of Dps (Alexa 594-labelled), upon the surfaces of E. coli cells (containing cytoplasmically-expressed eGFP) displaying LPS as an outer-membrane lipid. ***B.*** Scatter plots presenting forward-scatter (FSC) vs side-scatter (SSC) results from flow cytometry of XL1-Blue E. coli cells (control), incubated with HU, Dps, and both HU and Dps. ***C.*** Combined overlay of cell count vs FSC for XL1-Blue cells (control), incubated with Dps, HU, both HU and Dps, and Bovine Serum Albumin (BSA; negative control), with the inset showing the median FSC. Inset shows significance as: p-value < 0.05 represented as *, p-value < 0.0001 represented as ****, ns – non-significant.

### LPS and Dps engage in complex coacervation through biomolecular condensation

Figure 3A shows that Dps (emitting green light, due to its conjugation with Alexa Fluor 488) is driven to display liquid-liquid phase separation (LLPS) through macromolecular crowding by 6 % (w/v) PEG 6000, and that LPS (emitting red light, due to its conjugation with Alexa Fluor 594) also happens to colocalize within the same LLPS droplets. This suggests that Dps and LPS engage in complex coacervation to form biphasic condensates. Figure 3B shows that as the concentration of Dps protein is increased, there is a consequent increase in the turbidity seen due to phase separation, and that the presence of LPS consistently increases the degree of phase separation that is observed at all Dps concentrations. Figure 3C shows that for a fixed Dps protein concentration and increasing percentages of PEG 6000 above 2%, the presence of LPS dramatically increases the degree of phase separation that is undergone by Dps, which is seen at all concentrations of PEG 6000. Figure 3D shows that the addition of salt in the form of an additional 500 mM KCl dramatically reduces the degree of phase separation, i.e., it reverses the phase separation, entirely in line with the expectation that this would occur because Dps-LPS interactions are presumed to be largely electrostatic in nature (occurring between DNA-binding sections of Dps and the phosphate groups upon the head group of LPS). A Student’s t-test was performed upon the data presented in Figures 3B, 3C and 3D, to examine the statistical significance of differences observed for different conditions. The results of the analyses are shown using standard (asterisk) notations in Figures 3B, 3C, and 3D. They are presented in detail for Figure 3B in Supplementary Table ST2.

**Figure 3.**
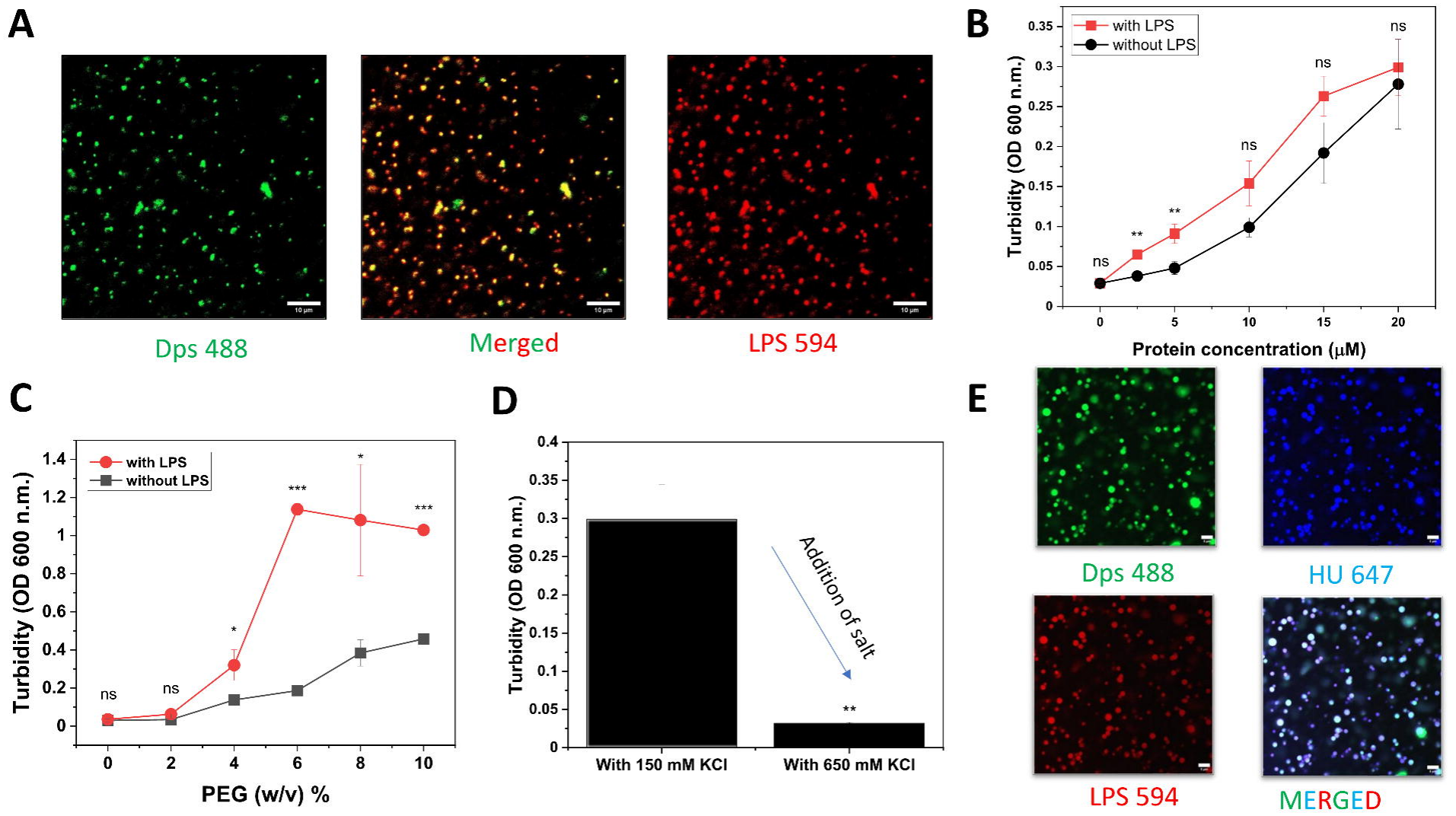
Dps binding to LPS leads to biomolecular condensation. ***A.*** Confocal microscopic images demonstrating phase separation undergone by Dps (Alexa 488-labelled) with LPS (Alexa 594-labelled) through complex coacervation. ***B to D***. Turbidity (600 nm) based monitoring of the phase separation of Dps with LPS as a function of protein (Dps) concentration, crowding agent (PEG 6000) concentration, and salt (KCl) concentration, demonstrating reversibility of Dps-LPS condensate formation effected by increased ionic strength. ***E.*** Confocal microscopic images of the phase separation through complex coacervation of Dps (12 μM dodecamer; Alexa 488-labelled), HU (50 μM; Alexa 647-labelled), and LPS (0.4 mg/ml; Alexa 594-labelled), in the presence of 6% (w/v) PEG 6000, in Tris Buffer (20 mM, 150 mM KCl; pH 7.4). Turbidity plots show significance as: p-value < 0.05 represented as *, p-value < 0.01 represented as **, p-value < 0.001 represented as ***, ns – non-significant.

It is worth noting that in all experiments presented here, LPS has been used as a proxy for DNA owing to the presence of sugars and phosphates in its head group. While both HU and Dps may be posited to bind to LPS, the binding of HU to LPS (involving the DNA-binding regions of HU) has been established previously whereas, in contrast, the binding of Dps to LPS was not established earlier, and has now been established through this short communication. Figure 3E shows that HU, Dps, and LPS can together form heterotypic polyphasic condensates, with different regions of condensates being rich in different constituents. The merged image shows a significant degree of colocalization between Dps (in green), HU (in blue), and LPS (in red), and yet individual spherical condensates as well as regions of such condensates can be seen to contain different relative amounts of the three constituents, as signified by differences of shades between droplets and within droplets, in the merged image.

## Discussion

The results presented above are to be seen in the light of other recent reports from our group. As emphasized in the introduction section, we have earlier established (i) that HU binds to LPS, as well as that HU forms LLPS condensates with DNA, and also that LPS coexists with HU and DNA in biofilm-simulating condensates of HU and DNA incorporating live E. coli cells, and (ii) that Dps forms LLPS condensates with DNA.

In the present paper, we establish that Dps binds to both free LPS (f-LPS) and to LPS on the surface of E. coli (c-LPS). Further, as with (a) HU and DNA, which combine to form LLPS condensates, both in vitro and in vivo, or with (b) Dps and DNA, which combine to form LLPS condensates in vitro (albeit of smaller diameter than HU-DNA condensates), or with (c) HU and LPS, which combine to form LLPS condensates in vitro (albeit of a lower degree of liquidity than HU-DNA condensates), we establish in this paper that (d) Dps and LPS also combine to form LLPS condensates. However, the LLPS undergone by the binding of Dps to LPS requires the presence of a macromolecular crowding agent such as PEG 6000 at a concentration above 2%. This is quite unlike HU-DNA condensates which require no other crowding agent, and which can mutually crowd each other to form LLPS condensates (Gupta et al., 2023).

Together with our previous descriptions of the colocalization of HU, DNA, and LPS in the extracellular milieu in biofilms containing large amounts of extracellular DNA (eDNA) expelled by cells undergoing explosive lysis (ostensibly involving cell-cell and cell-eDNA attachments mediated by LPS), the present work throws Dps also into this mix.

Dps is a DNA-binding protein from starved cells which mostly replaces HU in cells in stationary phase. Therefore, it is entirely likely that in any biofilm that contains eDNA expelled by cells undergoing explosive lysis, the DNA-binding NAP predominantly associated with such eDNA could be either HU, or Dps, depending upon whether cells in any particular region of a biofilm are still receiving nutrients, or starved of nutrients. Notably, there are mutually-contradicting reports in regard of the presence and potential importance of Dps in the milieu of a biofilm (Theoret et al., 2012; Devaraj et al., 2015), but there is no definitive report which asserts that there is no Dps in a biofilm. Rather, there are definitive reports that Dps is indeed present in biofilms made by bacteria such as E. coli and H. influenzae (Eboigbodin et al., 2008; Pang et al., 2012; Theoret et al., 2012). Therefore, just as the relative amounts of HU and Dps in the nucleoids of intact cells can vary with growth conditions (Talukder et al., 1999), so can the relative amounts of HU and Dps in the extracellular milieu in biofilms, depending on the age of the biofilm and the availability of nutrients, as well as upon the scavenging of cells by other cells.

Thus, it may be argued that the average bacterial biofilm contains all four of the following constituents, in addition to any minor NAPs and cytoplasmic molecules: (1) DNA, in the form of eDNA, expelled by cells undergoing explosive cell lysis, (2) HU, in the form of HU bound to eDNA expelled by cells, as well as free HU, (3) Dps, in the form of Dps bound to eDNA, as well as free Dps, since starved cells also accumulate free Dps, and (4) LPS, in the form of cell-surface LPS, or c-LPS, present on the outer membranes of intact cells present in a biofilm, c-LPS present upon membrane debris of cells that have undergone lysis, and free LPS, or f-LPS, in the form of LPS that has been shed by cells. It is important to understand the nature of the interactions amongst these four constituents, i.e., DNA, HU, Dps and LPS.

Our work, which has helped to delineate these interactions, is summarized in the schematic shown in Figure 4, which shows these four constituents and all combinations of the interactions that can take place amongst them.

**Figure 4.**
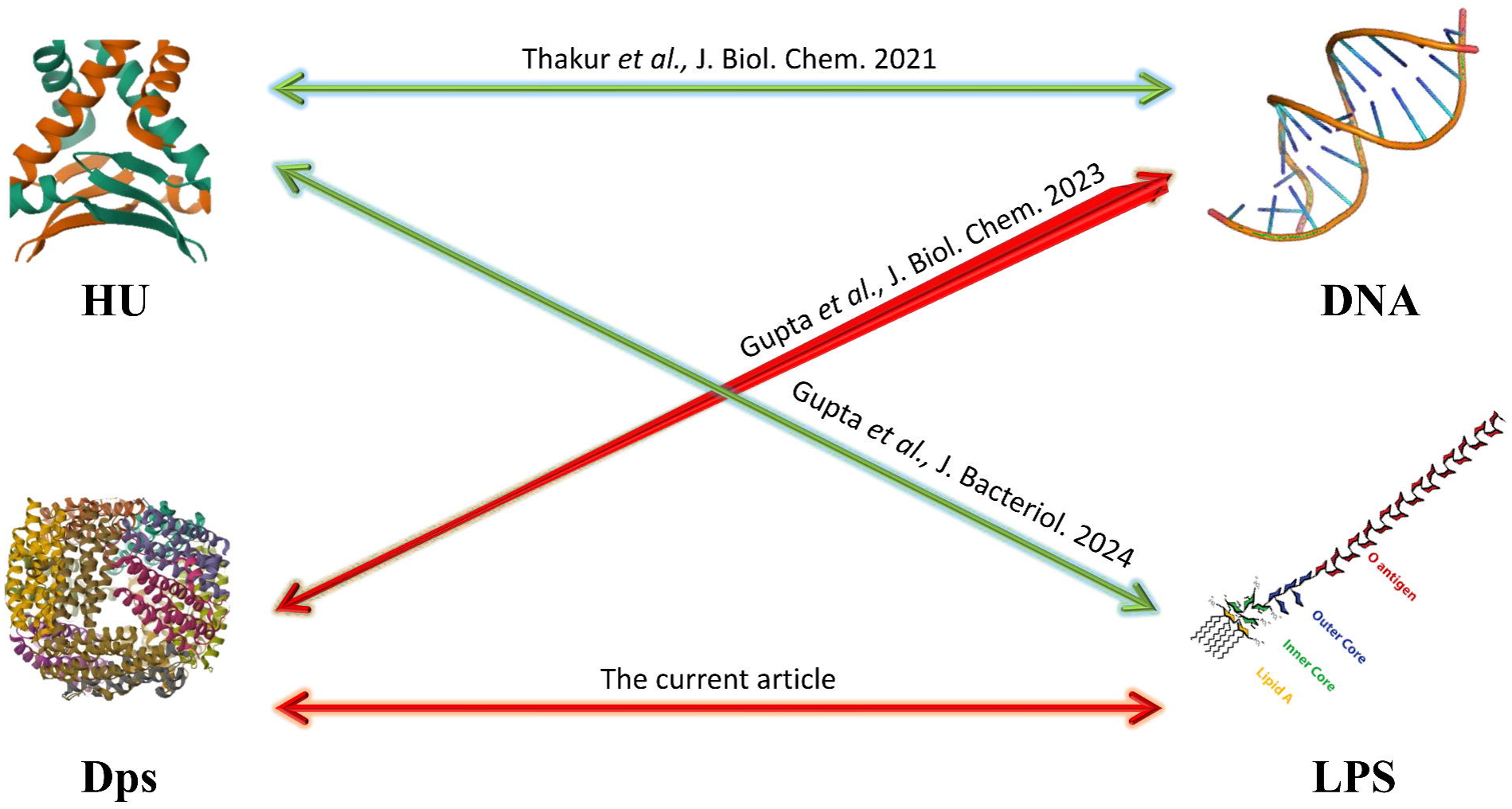
Schematic showing the complex interplay of interactions (double-sided arrows) between DNA Binding proteins (HU and Dps), DNA and extracellular DNA (eDNA) and free and cell-surface Lipopolysaccharide (f-LPS and c-LPS).

### Experimental procedures

Protein Purification and concentration estimation. The expression and purification of recombinant Dps and its cysteine-containing variants, and recombinant HU-B, was done according to protocols that we have previously described (Gupta et al., 2023; Gupta et al., 2024). Engineered E. coli strains pET-23a/BL21(DE3)pLysS* and pQE-30/XL1-Blue, respectively, were used for overexpression of Dps and HU. Ni-NTA (IMAC) chromatography was used to purify Dps, and HU-B. An additional ion exchange purification step was used for HU-B after purification by IMAC. Protein concentrations were estimated using absorption value measurements, with O.D_280_ of 1.0 corresponding to ∼1.24 mg/ml of Dps (∼5.3 µM dodecameric Dps), and ∼1.63 mg/ml of HU-B (∼87.9 µM dimeric HU-B). Dps was concentrated to a stock of about ∼ 30 µM of Dps dodecamer and transferred into 20 mM Tris containing 150 mM KCl prior to storage at -80°C. HU-B was dialyzed against 50 mM Tris buffer of pH 7.4, containing 150 mM KCl, concentrated to 3 mg/ml, partitioned into aliquots, flash-frozen in liquid nitrogen, and stored at −80 °C. The working concentration of Dps used was ∼23 µM of Dps dodecamer, as this corresponds to the average concentration of Dps within starved cells, which is ∼1,80,000 polypeptide chains per cell of 1 femtoliter volume (Talukder et al., 1999). Similarly, the working concentration of LPS used was ∼0.4 mg/ml corresponding to a concentration of 20 µM (comparable to the Dps concentration), assuming an average molecular weight of 20 kDa for the LPS molecule.

Flow cytometry. Flow cytometry was performed on a Becton-Dickinson Accuri C-6 cytometer and data was analysed using FlowJo software. XL1-Blue E. coli cells were used at an O.D._600_ of ∼1.0. Cells were incubated, or not incubated (after washing twice with 20 mM Tris and 150 mM KCl buffer) for 5 mins with 10 µM protein of interest, using the working concentration of the functional unit, i.e., dimeric HU-B and dodecameric Dps.

Dynamic Light Scattering (DLS). DLS measurements were made using a Malvern Zetasizer DLS instrument, using disposable cuvettes. LPS was used at a working concentration of 0.4 mg/ml. Dps was used at 12 µM concentration of the dodecamer.

Biolayer Interferometry. BLI measurements were on a ForteBio BLItz instrument. Ni-NTA-derivatized tips from ForteBio were used to examine interactions between LPS and tip-bound Dps, using a Dps dodecameric concentration of 10 μM, and 1 mg/ml LPS.

Turbidity assays. All components for turbidity measurements at 600 nm (O.D._600_) were mixed in a microcentrifuge (0.5 ml) tube and immediately transferred to an Eppendorf 96-well plate for absorption measurements using a BMG Labtech POLARstar Omega plate reader, at 37 IC.

Fluorescence labelling. The cysteine-mutant of Dps (S22C) was created and labelled as described previously (Gupta et al., 2023). Labelling efficiencies were calculated according to manufacturer’s protocols using absorption measurements on a scanning Cary 50 Bio UV-Vis spectrophotometer. Lipopolysaccharide labelled with AlexaFluor 594 was commercially acquired from Thermo Fisher. (Cat. No. L23353).

Fluorescence microscopy. Samples for microscopy were mixed immediately prior to visualization on a Zeiss LSM 980 system. Unlabelled samples (99 %) were spiked with fluorescently labelled samples (1 % of the working stock concentration). All images were analysed using Fiji ImageJ software.

Statistical analysis. All experiments were performed in triplicates. Data was plotted as mean ± SD. Scattered data points from independent experiments were also plotted. All data analysis, data fitting, and data plotting were performed using Origin Pro 2021b.

Some additional Materials and Methods are included along with Figure S1 in the Supplementary data file.

## Acknowledgements

We thank the Government of India for financial support (for equipment/consumables) extended through IISER Mohali, through the Ministry of Education Centre of Excellence grant in Protein Science, Design, and Engineering (MHRD-14-0064) awarded to PG, and TATA Sons for the TATA Transformation Prize Grant awarded to PG. We thank the DST-FIST grant scheme awarded to the Department of Biological Sciences, IISER Mohali, for confocal imaging. AG and SK thank the Department of biotechnology, Government of India, for doctoral fellowships.

## Author contributions

AG and PG conceived the work initially and initiated and carried out the work, with SK joining the work during its initial days, undergoing training and taking over the work from AG. The experiments were mainly carried out by AG and SK, under PG’s supervision and guidance. All three authors participated in data analyses, and interpretation, and in the preparation of the figures and the manuscript.

