## Supplementary Figures and Tables for "DNA binding protein from starved cells (Dps) forms phase separated condensates with lipopolysaccharide: Implications for biofilms"

**SUPPLEMENTARY FIGURE S1**

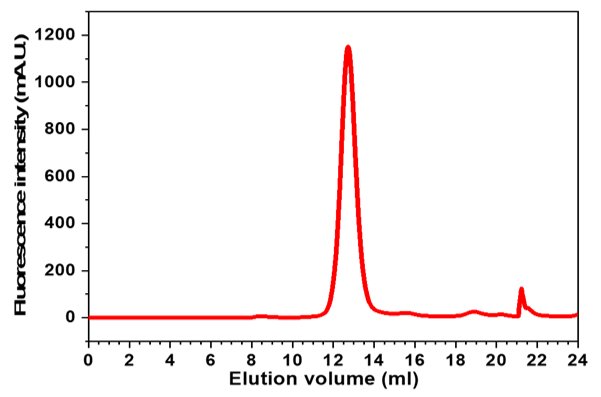

**Absorption at 280 nm (mAU)**

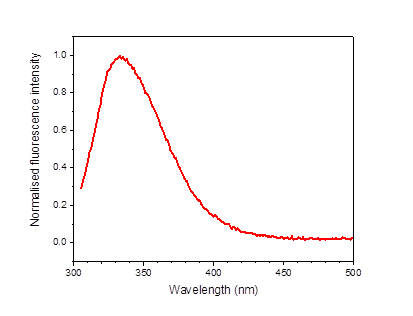

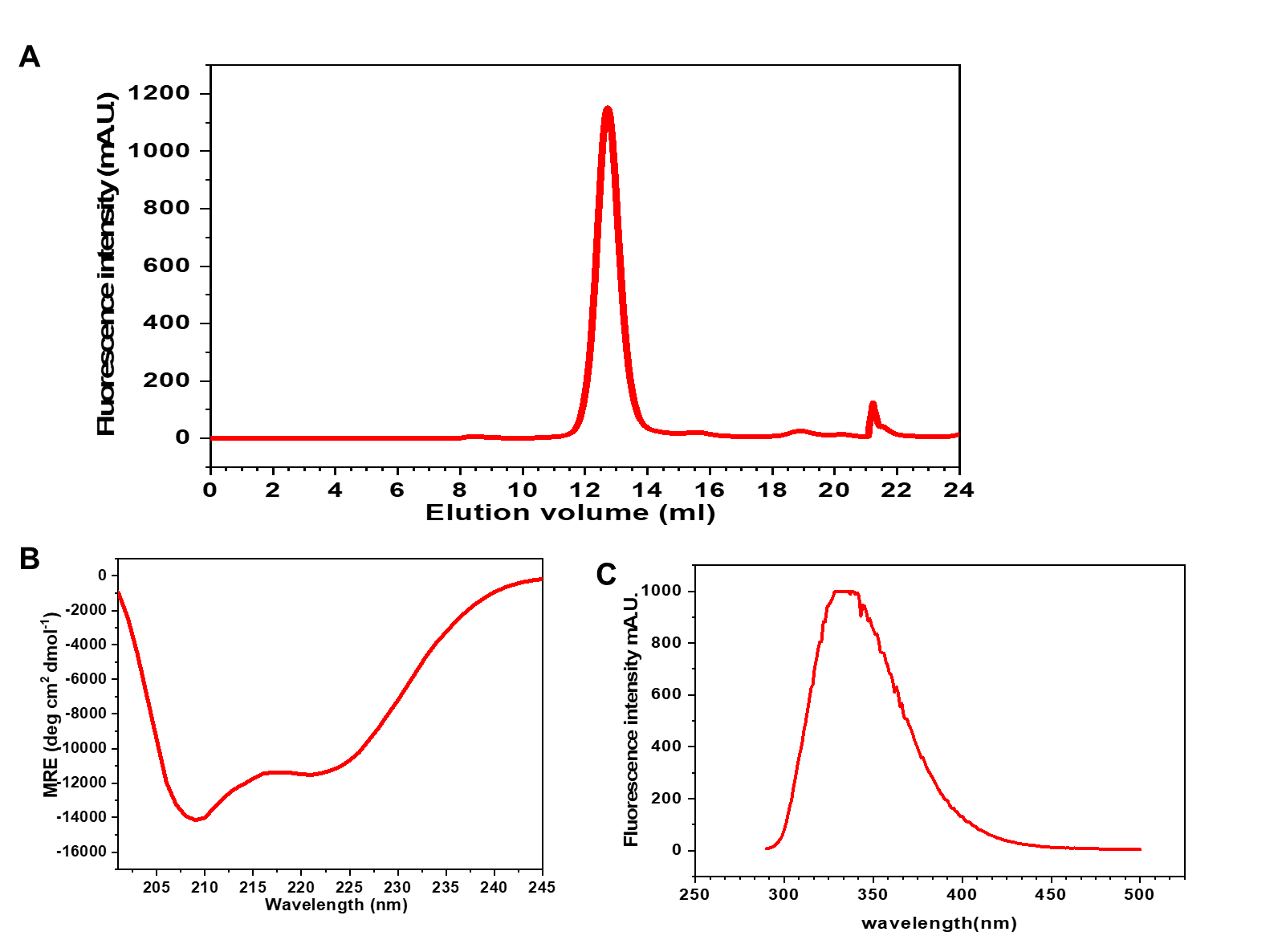
**A**

**C**

**Figure S1.** A) Size exclusion chromatographic profile (SEC) of recombinantly-purified Dps on a Superdex 200 increase column (calibration shows it to be a ~225 kDa dodecamer of a ~18.7 kDa Dps monomer); B) Circular Dichroism (CD) spectrum of the recombinantly-purified Dps protein (establishing helical nature and content); C) Intrinsic Tryptophan fluorescence spectrum of Dps (establishing that the molecule’s two tryptophan residues collectively emit maximally at ~333 nm, indicating burial within a native, folded structure).

**Supplementary Materials and Methods**

SEC was performed on an AKTA Purifier 10 chromatraphic workstation, using a Superdex-200 Increase column, with monitoring at 280 nm. Circular Dichroism spectra were collected on a Bio-Logic MOS-500 spectrometer, using a bandpass of 5 nm. Fluorescence spectra were collected on an Agilent Varian Cary Eclipse fluorimeter.

**Supplementary Table ST1**

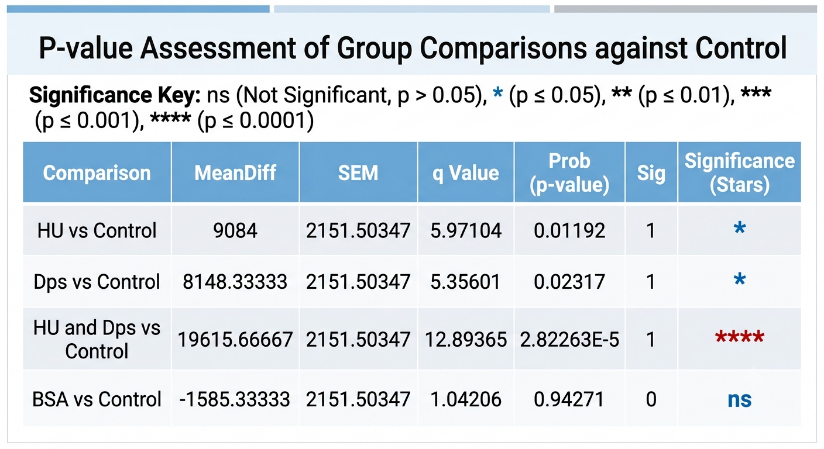

**Table ST1.** The statistical data analysis for Figure 2C (inset).

**Supplementary Table ST2**

| **Concentration (µM)** | **t** | **df** | **p** | **Significance** |
| --- | --- | --- | --- | --- |
| 0 | 0.000 | 4.00 | 1.00000 | ns |
| 2.5 | 7.304 | 3.82 | 0.00224 | ** |
| 5 | 5.164 | 3.48 | 0.00964 | ** |
| 10 | 3.127 | 2.71 | 0.05978 | ns |
| 15 | 2.704 | 3.46 | 0.06304 | ns |
| 20 | 0.551 | 3.36 | 0.61635 | ns |

**Table ST1.** The statistical data analysis for Figure 3B (inset).
